# Transmission potential of CRISPR-Cas9 engineered *Plasmodium falciparum* Kelch13 mutants in different East-African backgrounds

**DOI:** 10.64898/2026.12.22.776041

**Authors:** Nicholas I. Proellochs, Christoph Wenz, Rianne Stoter, Jordache Ramjith, Silvia Gilardi, Hester Vogelaar, Ezra Bekkering, Geert-Jan van Gemert, Sanne Grievink, Kjerstin Lanke, Varun Hosangadi, David A. Fidock, Victoria A. Ingham, Teun Bousema, Laura E. de Vries

## Abstract

The spread of partial resistance to artemisinins (ART-R) in Africa poses a significant threat to malaria control. ART-R is largely associated with PfKelch13 (PfK13) mutations that may impact parasite fitness. We investigated the effects of three common and clinically relevant PfK13 mutations, C469Y, R561H, and A675V, on resistance and transmission fitness by engineering them in four genetically distinct *P. falciparum* isolates. All PfK13 mutations increased parasite survival under artemisinin drug pressure and generally reduced the fitness of asexual blood-stages in the absence of drugs. PfK13 mutations did not lead to a consistent increase in gametocyte commitment or infection burden in mosquitoes whilst we observed reduced susceptibility of the transmission stages to dihydroartemisinin for the R561H in a single genetic background. These results suggest that PfK13 mutants can establish mosquito infections in a competitive environment like East Africa, without evidence for enhanced transmission in absence of drug pressure.

## Introduction

Artemisinin and its derivatives are front-line antimalarials that have greatly improved the treatment of both uncomplicated^1^ and severe malaria^2, 3^ and contributed to major reductions in the global malaria burden in recent decades^4^. *Plasmodium falciparum* parasites displaying artemisinin partial resistance (ART-R) first emerged and rapidly spread in Southeast Asia and have more recently emerged independently in Africa^5–8^. ART-R is defined clinically as a delayed parasite clearance *in vivo* (half-life of >5 hours after artemisinin treatment or parasite-positive 3 days post-artemisinin-combination therapy (ACT)) or *in vitro* by a >1% survival rate in a ring-stage survival assay after a 6-hour artemisinin exposure^9^.

Artemisinin activity relies on the parasite’s own digestive pathway, where activation occurs within the food vacuole by haem-mediated cleavage of the endoperoxide bridge. This leads to the formation of haem-drug carbon-centered radicals that can alkylate haem, proteins, and lipids, thereby generating reactive oxygen species, and resulting in parasite death^10^. Mutations in the PfKelch13 (PfK13) protein’s β-propeller domain are the predominant cause of ART-R^11^. PfK13 is a mediator of haemoglobin endocytosis, and mutations within this essential protein typically reduce the amount of PfK13, leading to a decreased uptake of haemoglobin in ring-stage parasites and subsequently to reduced activation of artemisinin^12, 13^. Additional impacts of mutations in PfK13 include, but are not limited to, altering intra-erythrocytic development and rewiring metabolic pathways^14–18^. However, the full extent of PfK13 impact on parasite biology is not completely understood.

There are numerous validated and candidate point mutations within the PfK13 β-propeller domain, with C469Y, R561H, A675V, and R622I being the most prevalent validated markers in East Africa and the Horn of Africa^19–25^. The survival advantage mutations in PfK13 confer in the presence of artemisinin, and fitness cost in absence of drug, depends on both the mutation and parasite genetic background^26–28^. It was long hypothesised that due to this impaired growth, parasites with PfK13 mutations would be outcompeted in polyclonal infections under low drug pressure, which are common throughout Africa^29^. However, the emergence and rising prevalence of PfK13 mutations in East Africa and the Horn of Africa^22, 23^ suggests that parasites harbouring these mutations may not be as disadvantaged as initially assumed or other (environmental and) parasite factors may play a role^23,30^.

One plausible explanation for the spread of PfK13 mutants in areas with high polyclonality, assuming a fitness cost as a result of a mutated PfK13, would be an increased transmission potential of ART-R parasites. Transmission to mosquitoes depends on the ability of asexual blood-stage parasites to commit and form mature female and male sexual stages (gametocytes) that activate within the mosquito midgut. Once an infection is established, the parasite oocyst enlarges over time and releases sporozoites that migrate to the mosquito salivary gland and render a mosquito infectious. A transmission advantage has previously been linked to mutations associated with sulfadoxine-pyrimethamine resistance, leading to increased gametocyte prevalence and longer gametocyte carriage^31^. The potential impact of PfK13 mutations on transmission between human and mosquito hosts is still largely unexplored. There are observations of higher gametocytaemia in patients or areas with slow parasite clearance following artemisinin treatment^32–34^ and, for a single ART-R field isolate, evidence for larger oocysts upon mosquito infection^35^. However, a transmission advantage was not consistently found in other field studies or in laboratory studies using field isolates^36–38^. Field observations are confounded by host factors influencing transmission and uncontrollable variation in ART-R abundance and infection duration in natural infections. The most informative approach to determine the impact of PfK13 mutations on determinants of transmission would therefore be to genetically engineer these mutations in different backgrounds and study their role in isolation.

In this study, we quantified the transmission impact of three validated markers of ART-R, namely the C469Y, R651H, and A675V mutations in PfK13 that are highly prevalent in East Africa. By introducing them using CRISPR-Cas9 in genetically distinct lab-adapted transmission-competent isolates from East Africa, we report a marked but variable effect of these mutations on parasite resistance and fitness as well as a possible impact on transmission potential.

## Results

### PfK13 mutations confer partial resistance to artemisinin

We used well-characterised *P. falciparum* isolates from three different areas in East Africa, i.e. NF165 from Malawi^39, 40^, NF172 from Rwanda^40^, NF180 from Uganda^37^, and the reference African isolate NF54. The NF165, NF172, and NF180 isolates have different mutations associated with drug resistance, such as mutations in *pfcrt*, *pfmdr1*, *dhfr-ts*, and *pppk-dhps* (Table 1). These three isolates also contain mutations in the *phosphoinositide-binding protein* (*px1*) locus that has recently been associated with decreased susceptibility to lumefantrine and artemisinin in clinical samples (Table 1)^41, 42^. We used these four lines to determine the resistance and transmission impact of the C469Y, R561H, and A675V mutations that are common in Uganda, Rwanda, Tanzania, and Kenya^22, 23^. These mutations were introduced by CRISPR-Cas9 after which gene-edited parasites were cloned by single-cell fluorescence-activated cell sorting. For all clones, the correct mutation and background were confirmed by sequence of *pfk13* and *ama1*, respectively. We quantified ART-R using the ring-stage survival assay (RSA) where parasites were exposed to 700 nM dihydroartemisinin (DHA) for 6h. Survival was calculated as a percentage of the parasitaemia observed at the 72h time point in DHA- versus DMSO-treated parasites^43^. For C469Y and R561H mutations, up to 4 clones per mutation were analysed in the RSA. For the A675V mutation only two clones were obtained that harboured the correct mutation in NF54, NF172, and NF180, as such two clones for all lines were initially analysed. Due to the large survival difference in the NF165 A675V clones C6 and C20, the remaining three NF165 A675V clones were also included in the RSA analysis. We observed sensitivity for all parental wild-type parasite (WT) isolates, with three having survival rates <1% and NF165 WT having a slightly higher average survival rate of ∼1.3% (Figure 1). The R561H mutation resulted in the most pronounced increase in parasite survival in RSA, being evident ranging from an average of ∼10% in NF172 to a ∼35% in NF165 (Figure 1). By comparison, survival rates were slightly lower for the C469Y mutants (∼10% in most backgrounds) and lowest for the A675V mutation that had only slightly enhanced survival (∼3%) in NF54 and NF180 with the exception of 2 clones in NF165 (clones 9 and 20) that displayed ∼20% survival (Figure 1). Interestingly, we observed clone-dependent effects on survival for each mutation in one of the genetic backgrounds. Where such clone-dependent effects were observed, both clones were used for subsequent analyses. In genetic backgrounds where no clone-dependent effects were observed, one clone was selected at random for further analysis.

**Figure 1:**
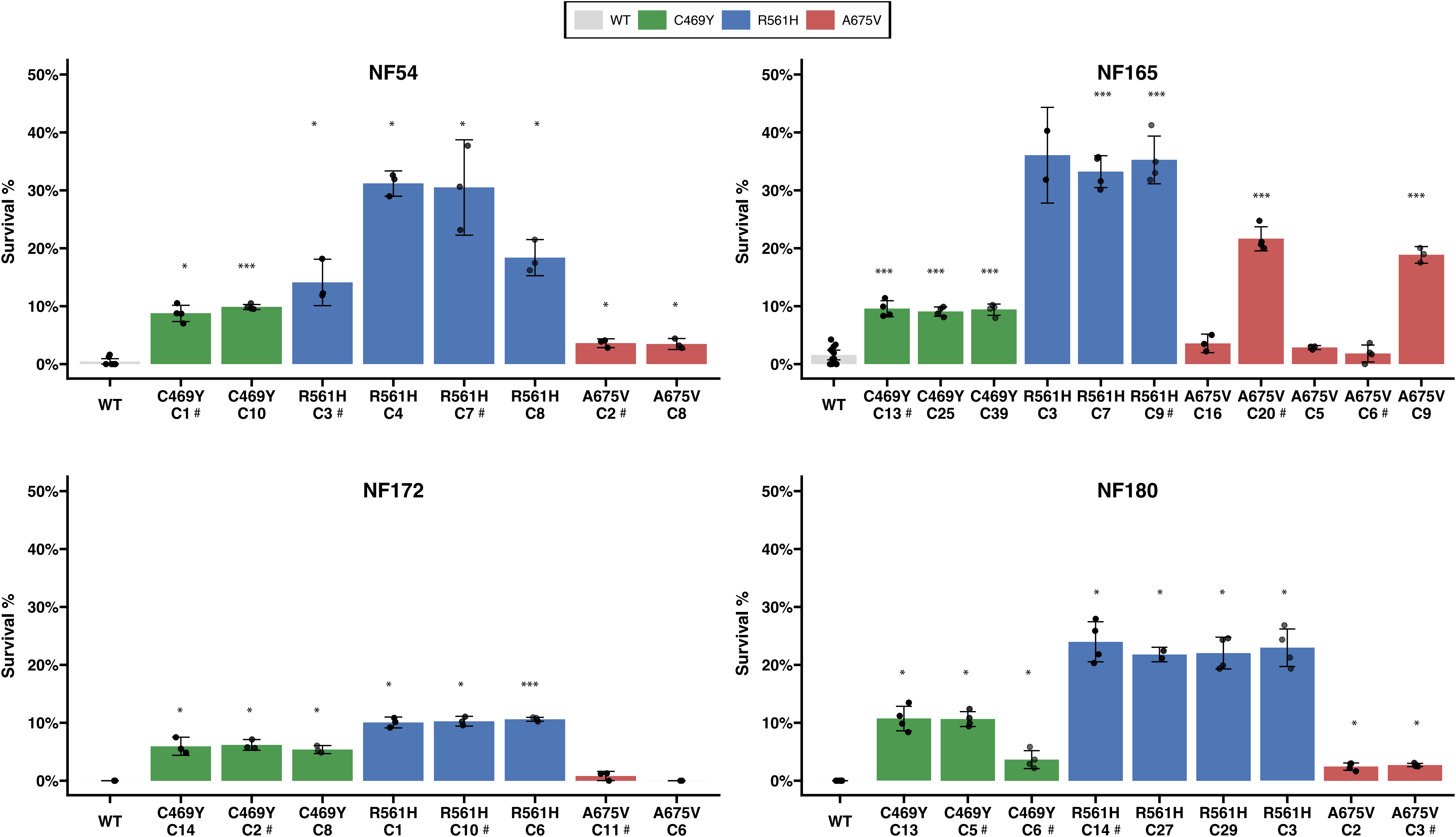
Variable levels of RSA survival are observed in gene-edited African parasite lines with PfKelch13 mutations. Parasite survival after exposure to dihydroartemisinin (DHA) of the different *P. falciparum* genetic backgrounds NF54, NF165, NF172, and NF180 and clones with the PfK13 mutations C469Y (green), R561H (blue), or A675V (red). The survival rates from the RSA for each parasite parental line and PfK13 clone following a 6h exposure to 700 nM DHA were calculated based on DMSO controls in duplicate wells. The dots represent biological replicates (n = 3-6) survival rates from microscopy counts at 66h following drug exposure. The error bars represent 95% confidence intervals with significance indicated by the asterisks above the columns (Holm-adjusted p-value * <0.05, *** <0.001). Clones selected for further analysis are indicated with symbol #.

**Table 1:** Drug resistance profiles of the parental parasite lines used in this study.

| Parasite Isolate | Origin | Drug resistance |  |  |  |  |
|  |  | Artemisinin | Artemether/Lumefantrine | Chloroquine | Pyrimethamine | Sulfadoxine |
|---|---|---|---|---|---|---|
| NF54 | Africa | - | - | - | - | - |
| NF165 | East Africa (Malawi) | - | PX1 (LID = M1701I; & L1571V, D1711N, 1297 NNV insert, 1673 SVKN insert) | PfMDR1 (Y184F) | DHFR-TS (N51I, C59R, S108N) | PPPK-DHPS (A437G, K540E) |
| NF172 | East Africa (Rwanda) | - | PX1 - (LMD; & I1294V, D1711N, 1295 NDV insert, 1673 SVKN insert) | PfCRT (M74I, N75E, K76T, A220S, Q271E, R371I);<br>PfMDR1 (N86Y, D1246Y) | DHFR-TS (N51I, C59R, S108N) | PPPK-DHPS (A437G, K540E, A581G) |
| NF180 | East Africa (Uganda) | - | PX1 - (PIN = L1222P, M1701I, D1705N; & S1673N, 1298 NNINNV deletion, 1686 VDNMYN deletion) | - | DHFR-TS (N51I, S108N) | PPPK-DHPS (A437G, K540E) |

### Impact of PfK13 mutations on fitness in asexual blood stages varies depending on genetic background

Of the selected ART-R mutants, we assessed possible fitness effects during asexual multiplication in competition growth assays in which we cultured mutant and parental wild-type parasites at a 50:50 ratio for 28 days and quantified the mutant to wild-type allele ratio by digital droplet PCR (ddPCR)^38^ every 4 days. R561H, which had the highest survival in RSA, was the only mutation that resulted in decreasing abundance in competition assays in all backgrounds (Figure 2A) and in most cases also showed the highest fitness cost (1.4%-12.1%) as calculated by the mean percent reduction in abundance per asexual blood-stage cycle (∼48h) (Figure 2B). Other mutants showed more background-dependent fitness effects, with NF165 being the only background where all mutations resulted in a marked fitness cost relative to the parental wild-type parasites (Figure 2A-B). The C469Y mutation in NF54 showed no statistically significant effect on growth (fitness cost = -0.14%, Holm-adjusted p-value = 0.74), whereas the NF172 C469Y mutant displayed a marked fitness cost (5.86%, Holm-adjusted p-value <0.0001) and NF180 C469Y C6 showed superior growth in competition (3.24%, Holm-adjusted p-value = 0.0006) (Figure 2A-B). The superior growth suggests a possible fitness advantage or is at least demonstrating no apparent fitness loss. While the link between fitness and survival under drug pressure for NF54, NF172, and NF180 largely fitted the recognised relationship — increased drug resistance being associated with a larger fitness cost in the absence of treatment^28, 44^ (Sup. Figure 1) — there were exceptions. In NF165, there was no clear link between survival and growth impact (Sup. Figure 1); these results suggest the fitness cost associated with mutations in PfK13 could be impacted by both the mutation and the genetic background.

**Figure 2:**
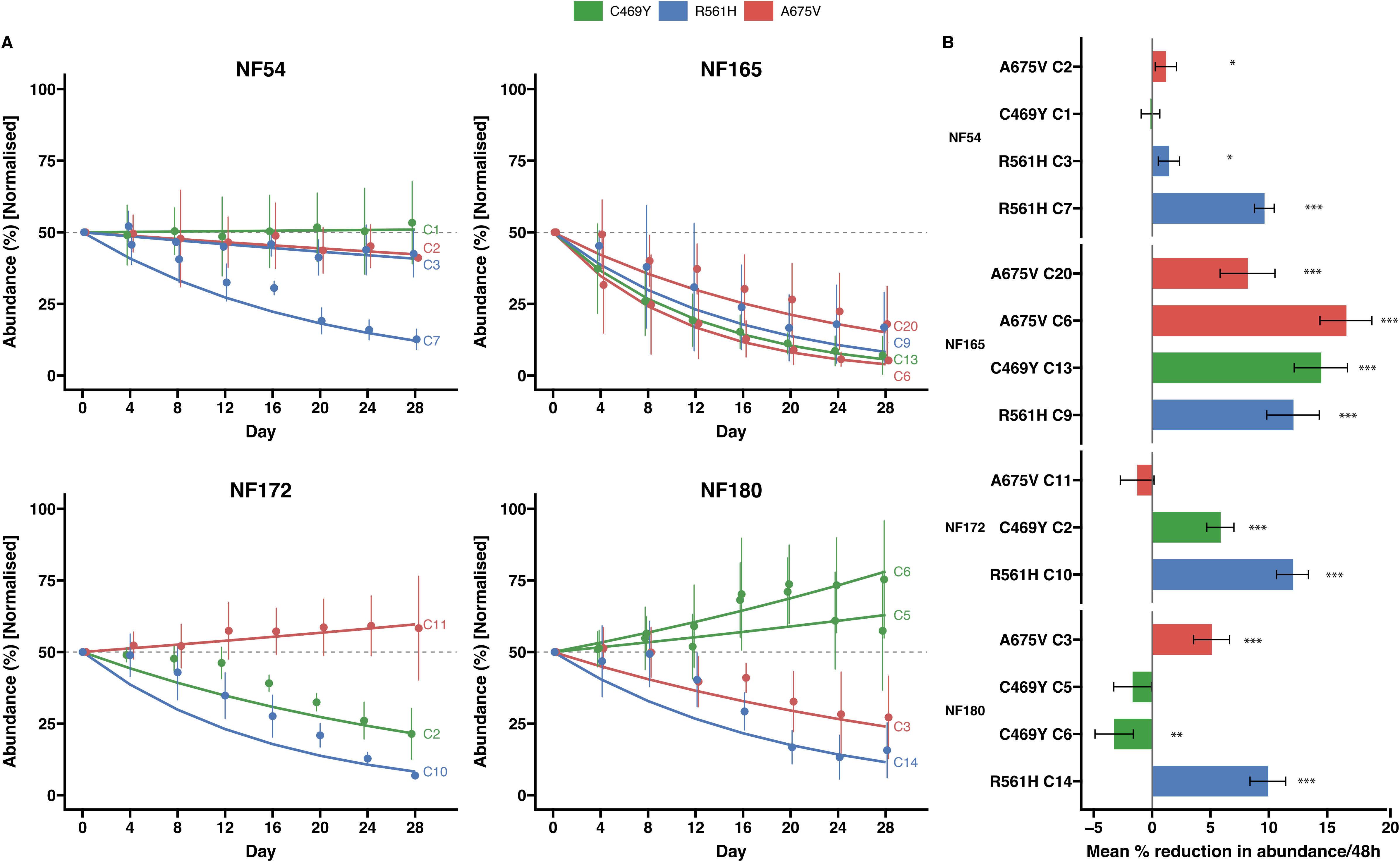
PfKelch13 mutations in African parasite lines are associated with variable fitness costs when cultured as asexual blood-stage parasites. The impact on parasite growth measured in competition growth assays with matched parental control (A) and shown as a mean change per cycle (B) and separated by background; NF54, NF165, NF172, and NF180 and clones with the PfK13 mutations C469Y (green), R561H (blue), or A675V (red). Age-matched parasite cultures normalised for haematocrit were set at a 50:50 ratio and diluted every 2 days, with samples taken every 4 days. Samples were stored in PBS:MagnaPure lysis buffer at -70°C until the end of the assay. DNA was purified and ratios of parent to PfK13 mutant were determined with ddPCR. All assays were performed in triplicate and normalised to 50% based on the Day 0 sample. The changes in ratios of Mutant:WT are modelled assuming exponential change. The dots represent the average ratios, and error bars are 95% confidence intervals with significance indicated in panel B by the asterisks to the right of the columns (Holml-adjusted p-value *<0.05, ** <0.001, *** <0.0001).

### Gametocyte commitment and maturation time are not consistently enhanced for PfK13 mutants

To assess whether mutations in PfK13 could confer a transmission advantage, we first explored the ability of these mutant lines to commit to sexual stages by quantifying gametocyte commitment, limited to a single round of induction, under three conditions^45^. These conditions reflected spontaneous commitment (serum) and commitment under two gametocyte inducing conditions: minimal fatty acid (mFA) medium and albumax medium. The R561H mutation in NF180 was the only mutant that displayed a significant increase in gametocyte commitment under albumax conditions (mean difference of 18.93, Holm-adjusted p-value = 0.0092), while six clone-medium conditions showed reduced commitment (Figure 3). Overall, we observed no evidence of a consistent increase in spontaneous or induced commitment of PfK13 mutant clones compared to their parental controls (Figure 3).

**Figure 3:**
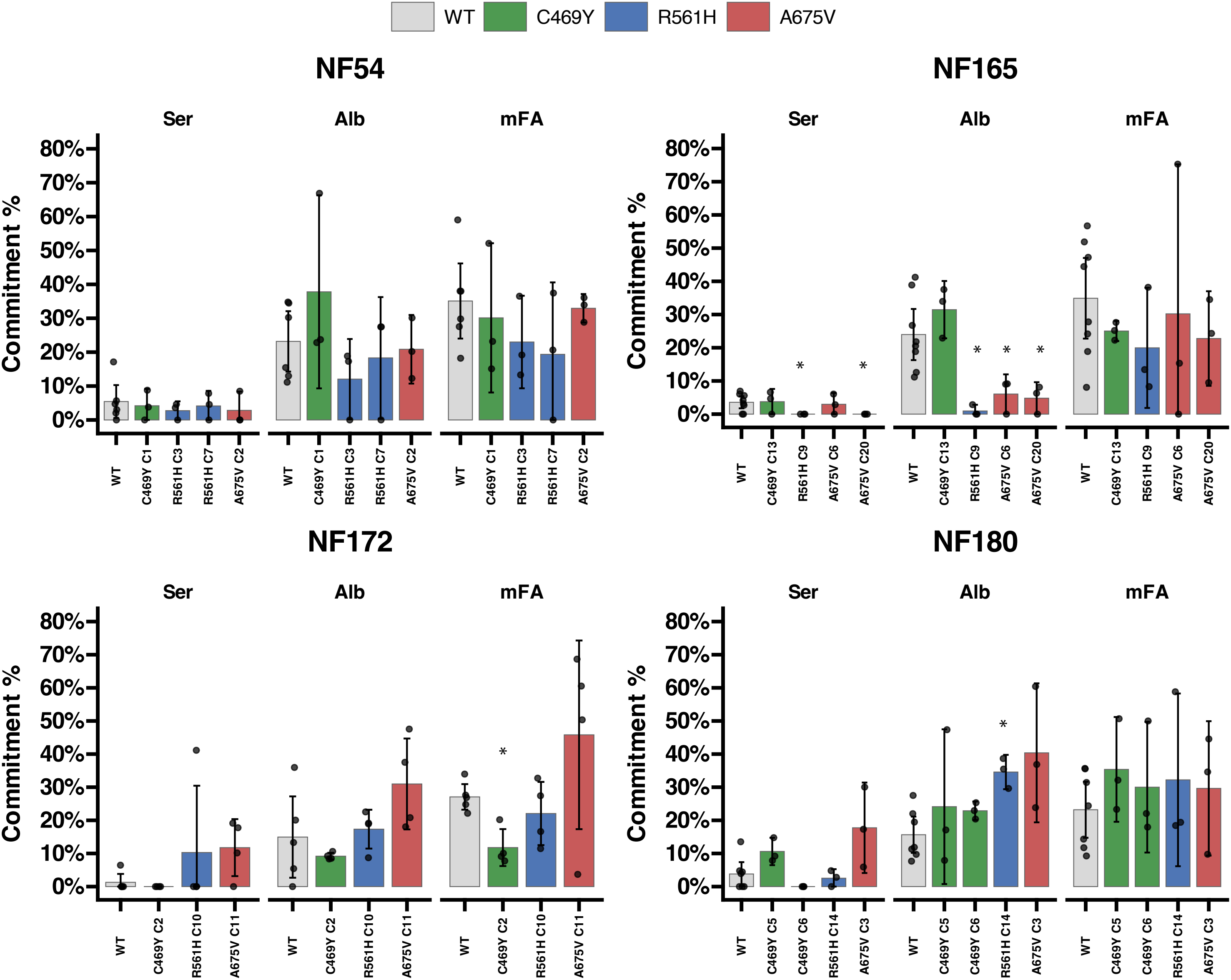
Sexual commitment rates vary by induction method but not PfK13 mutation. Commitment rates are shown of the selected PfK13 mutant clones C469Y (green), R561H (blue), or A675V (red) and grouped per background; NF54, NF165, NF172, and NF180. Sexual commitment is quantified from a single round using three different media types in a plate-based assay. Commitment rates are calculated by dividing the final gametocytaemia by the starting ring-stage parasitaemia in the same well in biological replicates (n = 3-6). Dots represent a single well from independent plates; error bars represent 95% confidence intervals with any significance observed indicated by the asterisks above the columns (Holm-adjusted p-value * <0.05). Ser, serum; Alb, albumax; mFA, minimal fatty acids.

In preparation for mosquito feeding assays, we tested whether gametocytes that developed from ART-R parasites reach maturity at the same timepoint compared to parental wild-type controls. For this, we quantified both exflagellation events as a measure of male maturity as well as the number of mature female gametocytes by the presence of Pfs25 on the parasite surface^46^ upon activation of gametocytes 8-13 days post induction. Maximum levels of maturation for males were typically observed at 10 days and for females between at 8-10 days post induction for NF54 WT and PfK13 mutants (Sup. Figure 2). The ability of male and female gametocytes to be activated declined rapidly after 11 days post induction, irrespective of the *pfk13* genotype.

### PfK13 mutations do not consistently increase transmission

Next, we assessed the transmission potential of PfK13 mutant versus parental wild-type gametocytes. For this, we induced gametocytogenesis in highly synchronised asexual blood-stage parasites using albumax induction^45^ allowing for multiple rounds of commitment. Gametocyte densities were normalised to limit flask to flask variation on transmission outcomes; experiments were conducted with the same mosquito batch for PfK13 mutant and parental wild-type gametocytes for each genetic background 11 days post-induction. We found no statistically significant differences after Holm-adjustment between individual mutants when compared to their respective parental control and, as typically observed in mosquito feeding experiments^47^, marked variation in oocyst intensities between experiments were observed despite gametocyte normalisation. When comparing transmission results for a single mutation using transmission data from all backgrounds combined, we also did not identify a significant effect on pooled mutation versus parental comparison (highest oocyst ratio of 1.869, Holm-adjusted p-value = 0.3922 for the C469Y mutation). In addition, we measured oocyst size as a proxy of parasite growth in the mosquito. We did not observe any significant differences in oocyst size across any of the mutant parasite lines compared with the respective parental controls (Sup. Figure 3).

### Transmission advantage of PfK13 mutations under drug pressure

To test for any impact of the PfK13 mutations on transmission under drug pressure, we selected the NF165 background as it resulted in the highest surviving mutants in the RSA (Figure 1). We first examined possible changes in artemisinin susceptibility in early-stage gametocytes. For this, we induced gametocytogenesis in highly synchronised asexual blood-stage parasites using albumax induction45, provided a 6h DHA pulse (or DMSO control) at day 5 when the cultures harboured mostly stage III gametocytes, and assessed male and female activation at day 11 post induction. For the NF165 parental control and PfK13 mutants, the total number of gametes was reduced by ∼99% following exposure to 700 nM DHA (Figure 5A-B). These data indicate that with or without a PfK13 mutation, early gametocytes are susceptible to a DHA pulse. Next we looked at the impact of DHA exposure on mature gametocytes. For this, albumax-induced gametocytes were exposed to 700 nM and 7000 nM DHA for 48h from day 9 post-induction, acknowledging that 700 nM did not fully prevent transmission in previous studies^35, 37^. Whilst the highest DHA exposure consistently reduced oocyst formation by >99%, variation was observed at lower more physiologically relevant concentration of 700 nM DHA exposure, with only the R561H mutant showing evidence for reduced DHA sensitivity and a 27.4% difference in transmission reduction compared to the NF165 parental control (Holm-adjusted p-value = 0.0252). There was no significant difference in transmission between the parental control and the A675V and C469Y mutants (0.869% difference, Holm-adjusted p-value = 0.8558 and -8.302% difference, Holm-adjusted p-value = 0.2872, respectively) (Figure 6, Sup. Figure 4).

**Figure 4:**
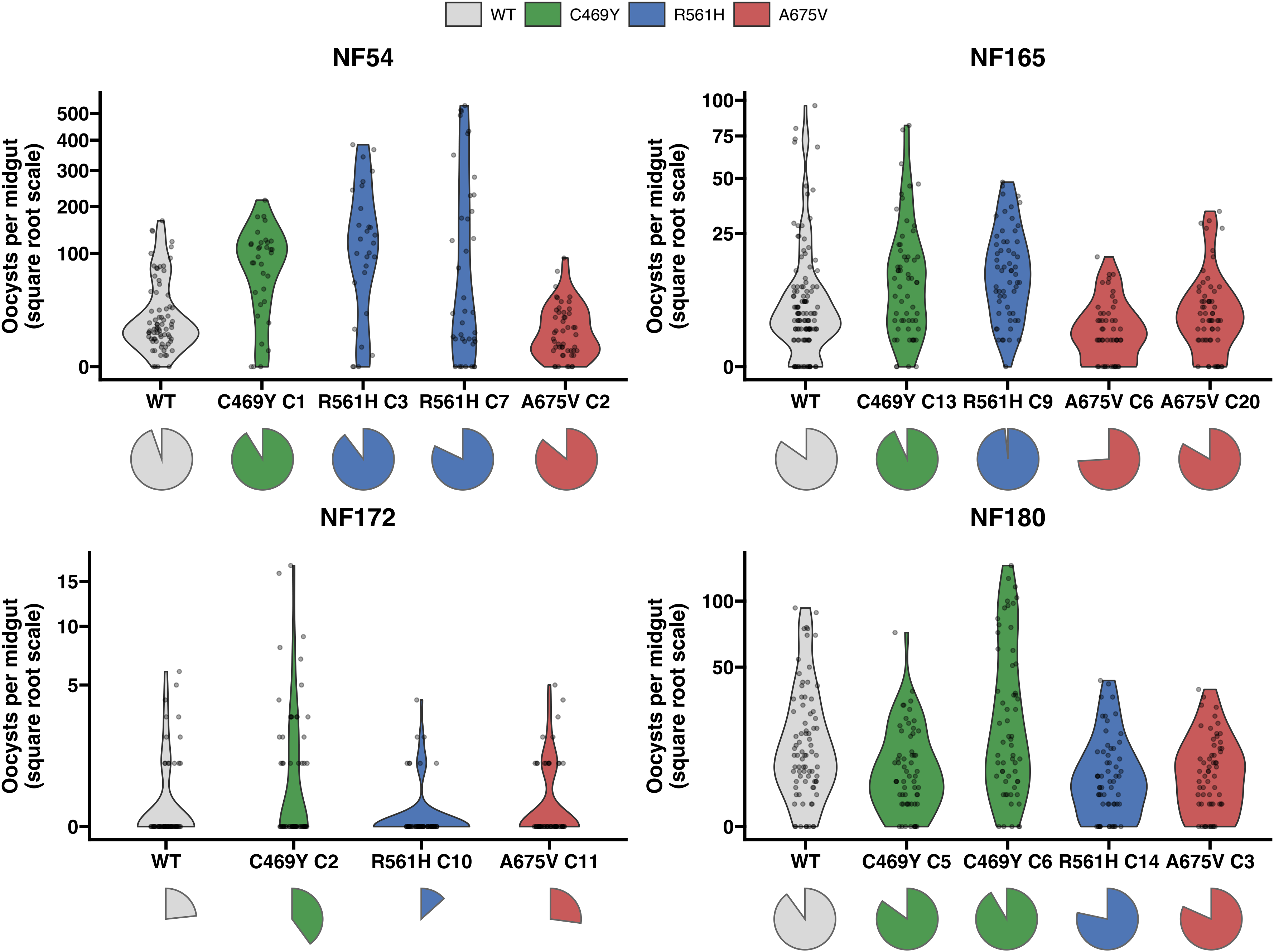
Infection of *An. coluzzii* female mosquitoes with NF54, NF165, NF172, and NF180 and the selected clones with PfK13 mutations C469Y (green), R561H (blue), or A675V (red). The oocyst intensity per midgut was quantified on mercurochrome-stained mosquito midguts on day 8 post-bloodmeal. A total of 20 mosquitoes per group per feed were analysed in three biological replicates, and in duplicate for the C469Y and R561H mutations in NF54. Dots represent the counted oocysts from a single midgut; error bars represent 95% confidence intervals. The prevalence rates are shown in the pie charts underneath each parasite line.

**Figure 5:**
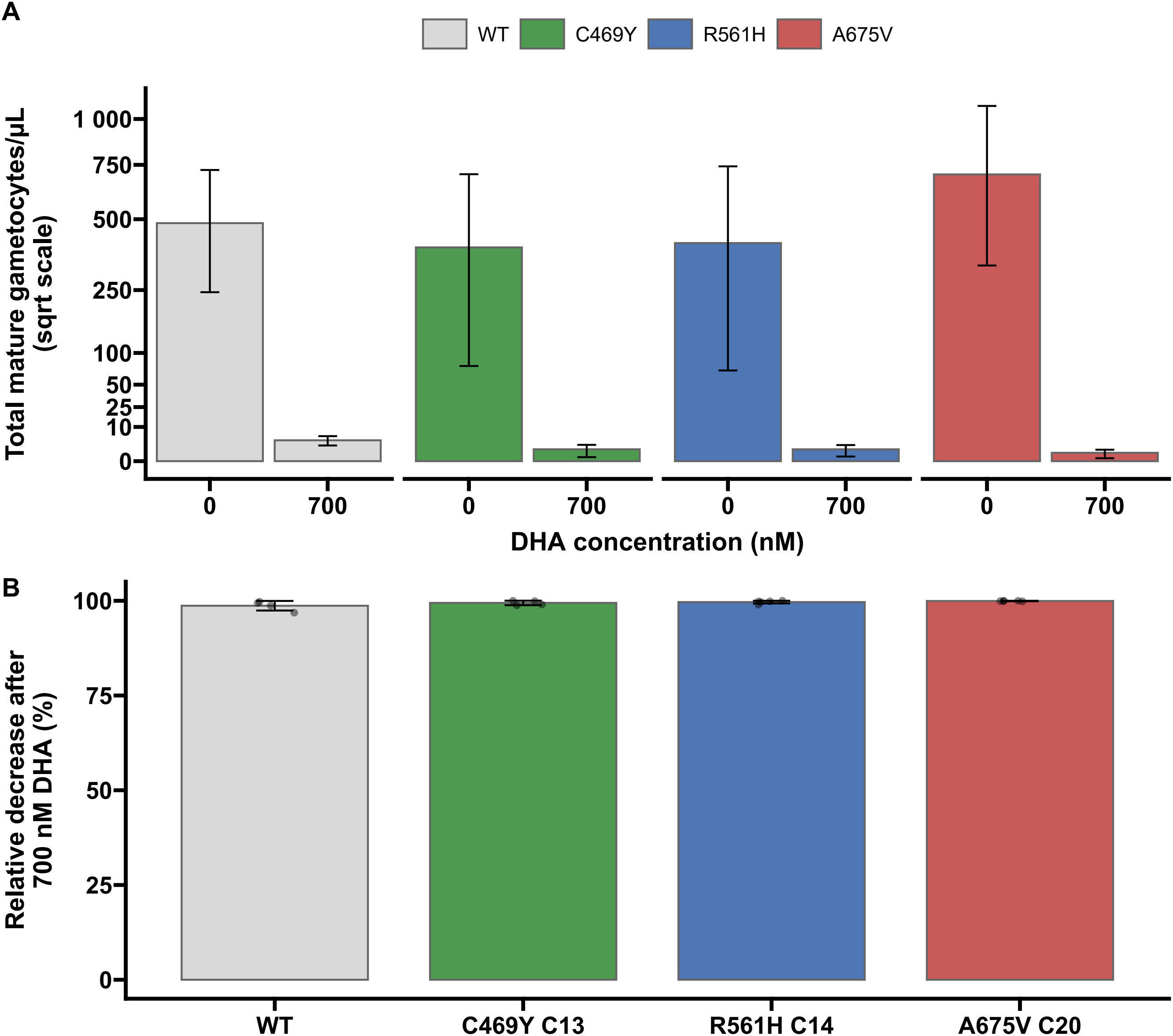
Exposure of NF165 parental and R516H C9 and A675V C20 to DHA during gametocyte development. Age-matched stage III gametocytes were exposed to a 6h pulse of 700 nM DHA or DMSO control. On day 11 post induction, mature gametocytes were counted using the exflagellation assay for males or anti-Pfs25 (alexa-488 conjugated) staining for females to calculate total mature and active gametocytes in both the DHA and DMSO control flasks (n = 4-5). The total mature gametocytes (A) and relative reduction between the DMSO and DHA (B) are shown with the error bars representing the 95% confidence intervals.

**Figure 6:**
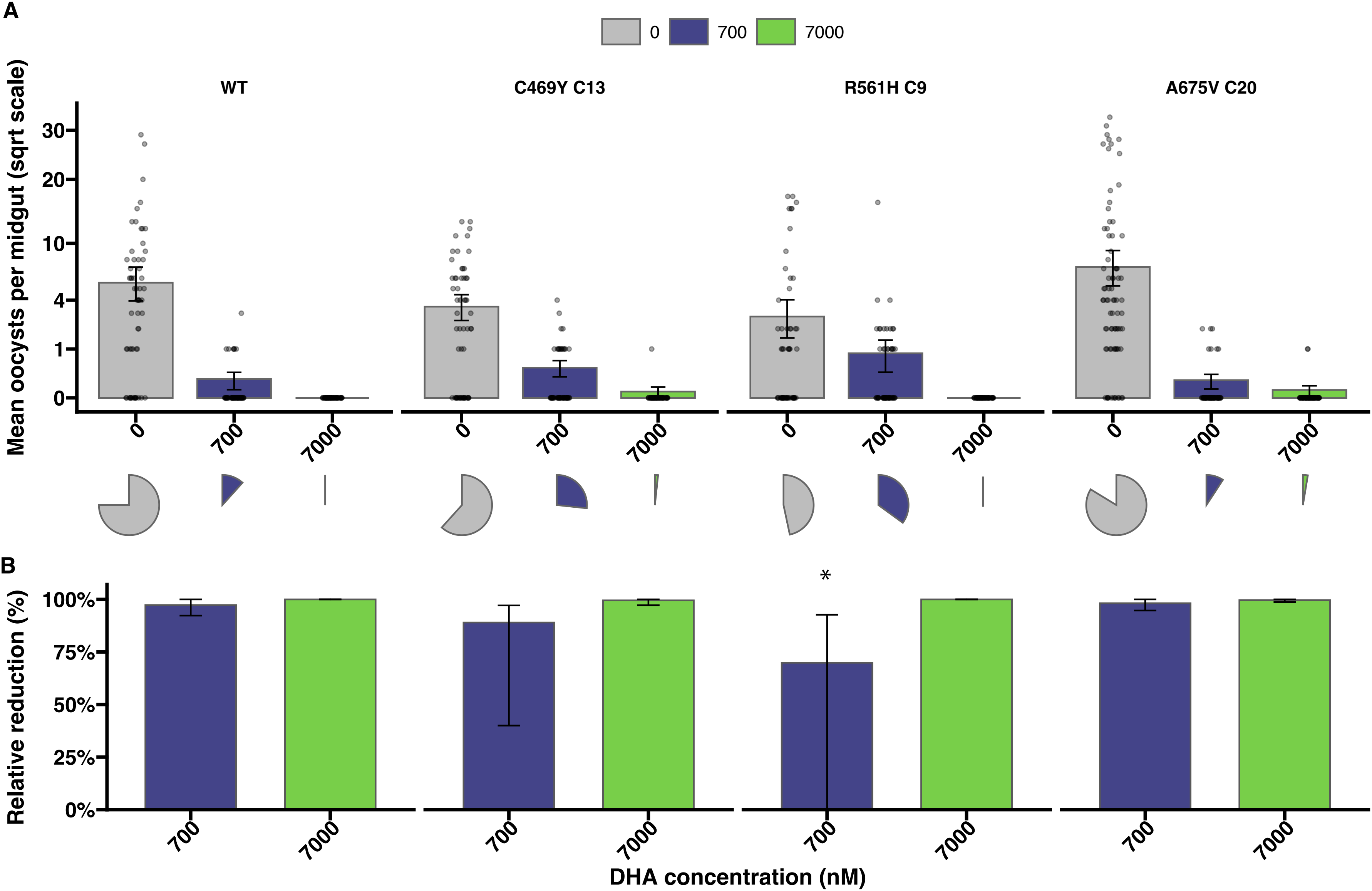
Transmission reduction in the presence of DHA. Oocyst densities (A) and relative reductions (B) observed following exposing stage IV and V gametocytes to 700 nM and 7000 nM DHA for 48h prior to being fed to female *An. coluzzii* mosquitoes in a bloodmeal. Midguts were dissected from 20 mosquitoes per cage on day 8 and the dots represent the number of oocysts from a single infected mosquito from triplicate feeds. The prevalence rates are shown in the pie charts underneath each condition in panel A. The error bars represent 95% confidence intervals. Any significance observed indicated by the asterisks above the columns in panel B (Holm-adjusted p-value * <0.05)

## Discussion

Here, we introduced validated markers of ART-R that are common in East Africa (C469Y, R561H, and A675V in PfK13) in four genetic backgrounds and examined their fitness in asexual and gametocyte stages. We observed that each of these PfK13 mutations conferred partial resistance in artemisinin exposure assays and commonly resulted in reduced parasite fitness in the absence of drug. While none of the PfK13 mutations consistently altered gametocyte commitment levels or transmission to mosquitoes, drug pressure can favour survival of PfK13 mutant asexual and sexual blood stages. The recent emergence and spread of ART-R in East Africa was unexpected, given the relatively high level of immunity in East African populations, large asymptomatic reservoir with competing parasite isolates and commonly reported fitness costs associated with PfK13 mutations^48^. We examined whether these mutants have a transmission advantage, which could contribute to their spread and was suggested by higher microscopy gametocyte prevalence in patients or areas associated with ART-R^32–34^. A fitness cost of ART-R parasites during asexual multiplication may provide a stimulus for higher gametocyte conversion^49–51^. In addition, PfKelch13 might have a (currently uncharacterised) role in transmission stages, given its expression in gametocytes and mosquito stages^52–54^. After confirming that the C469Y, R561H, and A675V PfK13 mutations reduced susceptibility of ring-stage parasites to DHA across genetically diverse parasite lines, we examined their possible impact on gametocyte formation and infectivity to mosquitoes in the absence and presence of drug pressure. We observed no consistent effects of the three PfK13 mutations on gametocyte commitment or transmission to *An. coluzzii* mosquitoes. Additionally, we did not find indications for an increase in oocyst size, as previously suggested^35^. Importantly, mosquito transmission assays with cultured gametocytes are inherently prone to variation^47, 55^, and therefore more suitable to detect large changes in transmission between different parasite clones that may also be influenced by mosquito-specific factors^56^. Our experiments demonstrate that PfK13 mutants can routinely establish mosquito infections, in contrast to a clinically relevant atovaquone-resistant parasite^57^ and indicate that the examined PfK13 mutations are unlikely to have a large effect on transmission efficiency in the absence of drug pressure.

Across genetic backgrounds, R561H consistently resulted in the highest level of survival of asexual parasites under artemisinin drug pressure, followed by C469Y, with the lowest resistance levels for A675V. This is broadly in line with other studies where R561H results in higher levels of survival in RSA whereas A675V has the smallest impact^26, 27^. Uniquely, we also assessed whether these resistance-conferring mutations affected the ability of DHA to prevent transmission to mosquitoes, as suggested by the observation that male gametocytes from field isolates with the Asian PfK13 C580Y and R539T mutations were less sensitive to DHA exposure^35, 58^. We observed that DHA strongly reduced transmission of both wildtype and PfK13 mutant parasites but that gametocytes of the NF165 R561H parasite were less susceptible to artemisinin exposure than the parental control. It is currently unclear whether our findings of higher infectivity of R561H mutant gametocytes under DHA reflect a direct function of PfKelch13 that is present in gametocytes^59^ or whether this finding bears relevance for malaria transmission in patients treated with artemisinin-based combination therapy.

It has been hypothesised that PfK13 mutants may be outcompeted in a highly competitive environment due to a fitness cost of the mutation. Whilst our competition assays broadly confirm that PfK13 mutations confer a fitness disadvantage, our findings confirm that fitness defects are not consistently observed for every genetic background^27, 28^. For example, the A675V mutation either resulted in a fitness loss or was fitness neutral, while the C469Y mutation appeared to lead to a fitness gain phenotype in one background. Although fitness gains have also been observed for other mutants^27, 42^, we interpret this with caution as evidence that there is no fitness cost associated with the mutation in this background. The variation between backgrounds suggests that differences in fitness may not be a result of only PfK13 mutations, as also recently suggested^60–62^, but rather an effect due to other (pre-existing) adaptations of the parasite that accommodate for physiological changes caused by mutant PfK13^15, 17^.

One unexpected phenotype that we observed in our RSA was significant clonal variation in survival for the same mutation-background combination derived from the same transfection. Previous studies have found varying survival levels when selecting parasites following drug exposure or in clones derived from genetic crosses^28, 63^, suggesting genetic or epigenetic changes to increase survival and possibly also affect parasite fitness. However, the NF54 R561H C3 and C7 clones were analysed by whole genome sequencing with no obvious mutations in known ART-R markers that could explain the variable survival or fitness (Wenz *et al.*, 2026, unpublished^64^). What factor(s) may explain these clone-specific effects remain unknown.

Our findings increase our understanding of the specific impact of PfK13 mutations on parasite transmission fitness in a manner that cannot be achieved with clinical ART-R parasite isolates that may differ in more aspects than simply PfK13 genotype. While we observed no evidence for enhanced transmission in the absence of artemisinin drug pressure, we observed a significant impact on oocyst intensity of the R561H mutant and survival of asexual blood stages of all PfK13 mutants following exposure to DHA. Our findings highlight that understanding the emergence and spread of PfK13 mutants may be more complicated than just understanding the phenotype of a single isolated mutation. It is therefore of great importance to uncover how parasites adapt to PfK13 mutations and what selective pressures lead to the evident spread of ART-R in Africa.

## Methods

### Parasite isolates and mutant line generation and maintenance

All parental and gene-edited parasite lines were maintained using the automated culturing system^65^ using RPMI media (RPMI1640 media with 25 mM HEPES, 365 µM hypoxanthine, and 26 mM sodium bicarbonate) supplemented with 10% human blood type A serum with 5% human blood type O^+^ red blood cells (RBCs) in 3% O_2_, 4% CO_2_ and 93% N_2_. Point-mutations were introduced using CRISPR-Cas9 as previously published^27^. Briefly, ring-stage parasites at approximately 5% parasitaemia were electroporated with 50 µg of purified plasmid in Cytomix. The transfected parasites were subsequently selected with 2.5 nM WR99210 (Jacobus Pharmaceuticals) for 5 days post electroporation in the automated culturing system. Clones were obtained by staining with Rhodamine123 prior to single-cell sorting in 10-20 wells of a 96-wells plate per parasite lines using a FACSAria^TM^ III (BD Biosciences) or Cytoflex SRT (Beckman-Coulter) Cell Sorter. All gene-edited and parental parasite lines were confirmed via amplicon sequencing of the *pfk13* propeller domain, *px1*, and *ama-1* (Sup. Table 1) to ensure the expected mutation and genetic background (Primers listed in Sup. Table 2). Parasite DNA was purified using the QIAGEN Blood DNA kit, and parental lines were sequenced on the Illumina Novaseq 6000 platform and analysed using the malaria profiler tool^66^. Prior to experiments, all parasite lines were synchronised through magnet separation or sorbitol lysis.

### Ring-stage survival assay

The RSA was performed as previously described^37, 43^. Briefly, schizonts were separated using Magnetic-Activated Cell Sorting (MACS) LS column by collecting the bound fraction and added to 2% haematocrit for 3-4h at 37°C. Newly invaded ring stages were subsequently separated by a second MACS procedure collecting the flow through. Parasites were diluted to 1% parasitaemia in 2% haematocrit and incubated in a 24-well plate at 37°C for 6h with either 700 nM DHA or 0.000075% DMSO in duplicate. The cultures were washed in 10 mL RPMI media and added to a fresh plate with 1 mL RPMI media supplemented with 10% serum and incubated for a further 66h at 37°C. Survival was calculated as a ratio of DHA- over DMSO-treated parasitaemia by counting a minimum of 1,000 RBCs from Giemsa-stained smears of each well 72h after start of the 6h treatment with DHA or DMSO.

### Asexual blood-stage competition growth assay

For the competition assay, parasites were age-matched using the two-step MACS separation procedure as described above. The two parasite lines were first diluted in-between MACS purifications and set up in the same batch of 5% haematocrit to ensure each parasite line was in the same haematocrit before mixing. Subsequently, the PfK13 mutant clone and parental wild-type line were added to the same T25 flask at 0.2% parasitaemia for each line, giving a starting ratio of 50:50. Every four days, 50 µL of the culture was collected, spun down to remove media and stored in 80 µL PBS and 250 µL MagNAPure lysis buffer at -70°C. Cultures were diluted back to 0.2% parasitaemia every 2 days and maintained up to day 28. Samples were processed and used in ddPCR as previously described^38^, with each ddPCR for C469Y, R561H, and A675V used in single reactions with primers/probes from BioRad.

### Sexual conversion assay

A single round of sexual commitment was set up as previously described^37^. Parasites were synchronised by enriching schizonts using single MACS separation as described above. At 20-24h post invasion parasites were set up at 1% parasitaemia in 5% haematocrit and in RPMI media supplemented with either 10% serum, 0.5% albumax (AlbuMAX II Gibco), or minimal fatty acids (0.35% fatty acid free BSA, 30µM palmitic acid, and 30µM oleic acid) and cultured for 36h in a 24-wells plate ADDIN EN.CITE ^45^. Subsequently, media was changed for RPMI media supplemented with 10% serum and heparin (43 U/ml) to ensure only a single round of sexual commitment. Conversion rates were calculated based on the ratio of gametocytes at day 5 and rings at 36h post induction counting a minimum of 1,000 RBCs on Giemsa-stained smears.

### Gametocyte production and analysis

To produce age matched gametocytes for mosquito feeding and DHA pulse, all parasite lines were synchronised as above in the sexual conversion assay and set up for albumax induction^45^. Following 36h on RPMI media supplemented with 0.5% albumax (AlbuMAX II Gibco), cultures were swapped onto RPMI media supplemented with 10% human serum for the remainder of the sexual stage development. For mosquito transmission experiments, gametocyte cultures were normalised and fed as described in the section below on day 11 post induction. For the early DHA pulse on day 5 post induction, 2 separate flasks of the individual parasite lines were first pooled and then split back over 2 flasks with one containing 700 nM DHA and the other 0.000075% DMSO. After 6h, the media was changed and cultures were maintained with RPMI media supplemented with 10% human serum until day 11 post induction when male and female activation were quantified. For every culture, RBC density was quantified on a hemocytometer. To assess mature and active gametocytes ookinete media (RPMI containing 20% serum and 100 µM xanthurenic acid) was made fresh every day and kept at room temperature. For exflagellation, gametocyte culture was mixed 1:1 with ookinete media and 10 µl was loaded on a hemocytometer. After 20 min incubation, exflagellation was quantified in duplicate using a Zeiss Axio Scope A1 microscope equipped with an AxioCam ICc1 camera. Female gametes were quantified as previously published^46^. Briefly, gametocyte culture was diluted 1:4 in ookinete media in sterile tubes and incubated at room temperature for 24h. Samples were spun down, resuspended with 10 µl of Dylight 488-labelled anti-Pfs25 (mAb 32F81) antibody and incubated for 30 min. Subsequently, samples were washed by adding 1.5 ml PBS and spun down. Pellets were resuspended in 20-30 µl PBS and loaded on a hemocytometer. Sample volume was measured, and Pfs25-positive cells were counted in duplicate using a Zeiss Axio Scope A1 microscope equipped with an AxioCam ICc1 camera. For the gametocyte maturation assay, gametocytes were set up as described above. Male and female activation were also assessed from day 8 until day 13 post-induction, as detailed above, with the female activation assay shortened to 6h incubation in ookinete media to assess males and females on the same day.

### Mosquito breeding and membrane feeding assays

The laboratory colony of *An. coluzzii* (N’gousso strain, originally colonised by IRD/OCEAC in Yaounde, Cameroon) was maintained under controlled conditions; 27°C 80% humidity and a 12-hour reverse day-night cycle. All parasite lines were normalised to add the same number of gametocytes into every bloodmeal. For membrane feeding assays, each PfK13 mutant was fed to the same mosquito batch as the parental wild-type control. Each parasite line was normalised by first quantifying RBC density on a hemocytometer and gametocytaemia on a Giemsa-stained smear adding 500,000 gametocytes day 11 post induction in a bloodmeal with 180 µL packed RBCs and 150 µL human serum. For the DHA exposure 2 day prior to feeding, 300 µL gametocyte culture was added to 3 separate 1.5 ml tubes and incubated with either 0, 700 nM, or 7000 nM DHA. Media and drug were changed after 24h, and after 48h parasites were fed to mosquitoes in a bloodmeal containing 0, 700 nM, or 7000 nM DHA^37^. For all feeds, approximately 1-5 day old female *An. coluzzii* mosquitoes were blood-fed for 10 min using glass membrane mini-feeders and partial and unfed mosquitoes were removed. Fully fed mosquitoes were maintained at 26°C 80% humidity with access to 5% glucose solution.

Eight days post-infection, 20 mosquito midguts were dissected and 10 were stained in 1% mercurochrome for 5 min and oocysts were quantified using a Zeiss Axio ICc microscope. The remaining 10 midguts were stained in 1% mercurochrome for 10 min, placed on a 10-well slide and covered with a glass coverslip. Images were made using the Basler acA5472-17uc camera on a Zeiss Axio Scope A1microscope and analysed for oocyst intensity and size by the Oocystmeter using a script with automated image mapping^67^. Oocyst intensities and sizes were adjusted for not-correctly identified oocysts if the oocyst intensity was <100. All parental and mutant clones were able to transmit at similar prevalence. To ensure accurate comparisons for oocyst intensities we removed failed feeding assays if NF54, NF165, or NF180 parental lines did not reach a 60% prevalence cutoff. The NF172 isolate is a known low transmitting line so no cutoff was possible in this background.

### Statistical analysis

Statistical analyses were conducted in R (v4.6.0). RSA results were summarised as survival after 700 nM DHA exposure relative to DMSO controls. Mutant clones were compared with wild-type controls using t-tests within each parasite background. Additional mutation-level comparisons pooled observations across the available clones within each background. Differences were expressed in percentages.

For competition growth assays, mutant-to-parental wild-type ratios were normalised to the day 0 ratio and analysed on the log scale, assuming exponential change in relative abundance over time; clone-specific growth slopes were estimated separately within each background using linear mixed-effects models with replicate-level random intercepts. Each slope was tested against zero using Satterthwaite-approximated degrees of freedom, representing no change in mutant abundance during competition. The estimated percentage reduction in abundance per 48-hour cycle was calculated as 100 × [1 − exp(2β)], where β is the slope per day. Confidence intervals for this reduction were obtained by transforming the profile-likelihood confidence limits for the slope. Sexual commitment percentages were compared between each mutant clone and WT using t-tests, separately within each background and medium. Differences were expressed in percentages. Peak-normalised maturation measurements were summarised descriptively by sex, clone and day, first averaging within experiment round and then across rounds.

Transmission outcomes were analysed using paired experiment-level comparisons. Individual oocyst counts, including zeros, were transformed as natural log(count + 1) before calculating group means within each experiment. Positive oocyst-area measurements were analysed on their original scale. For each comparison, only experiments containing both groups with usable outcomes were included. Within-experiment differences were analysed using two-sided one-sample t-tests, with each complete experiment contributing equally and degrees of freedom equal to the number of paired experiments minus one. Exponentiated count contrasts were reported as ratios of geometric means of count + 1; area contrasts were reported as mean differences in µm². For pooled mutation comparisons, observations from available clones were combined within each background-experiment combination to calculate mutation-group means. The resulting within-experiment contrasts were pooled across backgrounds. Early-stage DHA effects were summarised descriptively as experiment-specific percentage reductions in total mature gametocyte density relative to controls. Descriptive mean intervals were calculated as mean ± 1.96 standard errors. For mature-stage DHA experiments, transmission-reducing activity and relative prevalence reduction were calculated as 100 × [1 − treated/control], using each clone’s own control mean count or infection prevalence. Confidence intervals were obtained from the 2.5th and 97.5th percentiles of 10,000 bootstrap replicates, resampling experiments independently within clone-dose groups. Differences from WT were expressed in percentage points, with approximate two-sided bootstrap tail probabilities. Reported confidence intervals were individual 95% intervals without multiplicity adjustment. P-values were adjusted using the Holm’s method to correct for multiple testing. Results from statistical analyses are shown in the source data.

## Acknowledgements

We would like to thank Jolanda Klaassen, Laura Pelser-Posthumus, and Astrid Pouwelsen for breeding of mosquitoes and handling of the infected mosquitoes. We would also like to thank the RTC Flow Cytometry for access to their instruments. NP is further supported by the Dutch Research Council (NWO) under the grant [grant ID https://doi.org/10.61686/VEDHA78669]. LEdV acknowledges the support and funding from the Dutch Research Council (NWO) under the grant [grant ID https://doi.org/10.61686/QCMAK98128]. DAF gratefully acknowledges support from the NIH (R01 AI109023). VAI was funded by the Deutsches Zentrum für Infektionsforschung (DZIF, TTU03.705) and ERC Starting Grant (Project Number 101075634, ReMVeC). This work was supported by a fellowship from the Netherlands Organization for Scientific Research (Vici fellowship NWO 09150182210039).

## Figure Legends

**Sup Figure 1:** Impact of growth based on RSA survival rates. Growth is plotted against survival rates from the RSA for each PfK13 selected clone grouped per background; NF54, NF165, NF172, and NF180 and clones with the PfK13 mutations C469Y (green), R561H (blue), or A675V (red). A negative competition effect indicates mutants with a slower growth rate compared to WT, whereas a positive competition effect indicates mutant parasites growing faster than the WT controls. The underlying detailed data on *in vitro* parasite resistance in the RSA are presented in Figure 1; data on growth rates are presented in Figure 2.

**Sup Figure 2:** Timing of sexual maturation from a single induction round of NF54 parental and ART-R clones. Sexual commitment was induced via the albumax induction method in a 5 mL culture in the automated shaker system. Following 36h, media was exchanged for serum media with 43 units heparin to prevent additional rounds of RBC invasion to assess a single round of committed sexual stage parasites. From 8 to 13 days, 200µl of culture was removed to assess exflagellation 20min post-incubation in ookinete media and anti-Psf25 antibody staining (following 6h incubation in ookinete media) to calculate number of mature gametocytes^46^. All samples are expressed as normalised to the maximum for males (left panel) and females (right panel).

**Sup Figure 3:** Analysis of oocysts size in the selected PfK13 clones C469Y (green), R561H (blue), or A675V (red). Images that were used for oocyst counting with the Oocystmeter (data included in Figure 4) were used to quantify size; the oocyst area is shown in µm^2^. The dots represent the average oocysts size in a single midgut. Midguts with <3 oocysts were excluded from analysis.

